# Inhibition of IGF1R by Linsitinib sensitizes cells to platinum-based chemotherapy in three-dimensional patient avatars of high-grade ovarian cancer

**DOI:** 10.64898/2026.12.10.772843

**Authors:** David Holthaus, Jan Hendrik Schiepanski, Jan Dittrich, Raihanatul Anwar, Antonia Grogro, Christoph Rogmans, Alvaro Quevedo-Olmos, Annika Brauer, Svenja Andreas, Dorothea E. Peters, Leticia Oliveira-Ferrer, Jörg-Paul Weimer, Norbert Arnold, Susanne Wiegand, Michael Forster, Ibrahim Alkatout, Nicolai Maass, Marion Tina van Mackelenbergh, Dirk O. Bauerschlag, Nina Hedemann

## Abstract

Ovarian cancer (OC) is the leading cause of cancer related deaths in gynecological malignancies. Poor prognosis is largely caused by development of chemotherapy resistance during disease progression. Inhibition of *A disintegrin and metalloprotease 17* (ADAM17) has been showing promising results in *in vitro* experiments to sensitize cancer cells to chemotherapy. Yet, there are no FDA-approved inhibitors available for clinical therapy. For identification of alternative targets downstream of ADAM17, we investigated the effect of Cisplatin induced, ADAM17 dependent activation of Receptor Tyrosine Kinase (RTK) and the ability to exploit targeted RTK inhibition for re-sensitization to Cisplatin treatment. Using semi-quantitative screening methods, we showed that Insulin-like growth factor 1 receptor (IGF1R) is highly phosphorylated during chemotherapy, which can be reduced by ADAM17 inhibition. We confirmed that *in vitro* inhibition of IGF1R using Linsitinib sensitizes OC cells to platinum-based chemotherapy. Using primary OC spheroids and organoids we demonstrated that co-treatment of Linsitinib and platinum strongly reduced the required dose of platinum to induce similar cytotoxic effects, suggesting a potential clinical usage to reduce chemotherapy-induced side effects. Importantly, in 3D-set-ups, significantly lower amounts of Linsitinib were required to induce a similar cytotoxic effect compared to 2D-set-ups. Applying functional testing in organoids revealed resistant patient groups that benefited most of either combinatorial treatment with Cisplatin and Linsitinib or Linsitinib-only. These results highlight the importance of functional patient stratification before treatment and re-evaluation of RTKs like IGF1R as essential mediators in chemoresistance in the era of personalized medicine and functional *in vitro* testing. Patient stratification and combinatorial treatments with comparably low dose of therapeutics might be an efficient way to overcome treatment resistance to platinum monotherapy in OC.

**Significance:** Phosphorylation of the Insulin-like growth factor 1-receptor drives resistance to platinum-based chemotherapy in ovarian cancer. This resistance can be overcome by combinatorial treatment with low-doses of Linsitinib in 3D models.

## Introduction

Ovarian cancer (OC) is ranking fifth in cancer-related deaths among women and is the leading cause of cancer related deaths affecting the female reproductive system [1]. Approximately 90% of ovarian cancer cases belong to the epithelial type, predominantly high-grade serous tumors, known for poorest prognosis [1]. Notably the common serous subtype tends to show an aggressive nature and is thus in 50% of cases diagnosed in stage III or above, leading to one of the main causes of the poor prognosis [2]. The average 5-year survival rate of 50% indicates the urgency for more effective treatment approaches [1,2]. Poor prognosis is often caused by declining efficacy of chemotherapy agents during the disease progression [3].

Core principles of first line therapy encompass surgery alongside platinum-based polychemotherapy, combined with bevacizumab and PARP inhibitors. The efficacy of platin-based therapy typically declines throughout the therapy leading to recurrences, hence causing progressive disease and increased mortality [3]. We have earlier demonstrated that *A disintegrin and metalloprotease 17* (ADAM 17) inhibition increases cell death in ovarian cancer cells lines when administered in combination with Cisplatin [4,5]. ADAM17 is physiologically involved in multiple crucial signaling pathways that promote tissue regeneration and organogenesis [6]. Its substrates include growth factors such as amphiregulin (AREG) and transforming growth factor alpha (TGF-α) [6–8], which enhance growth receptor activation, as for example the Epidermal Growth Factor Receptor (EGFR). EGFR is a member of the receptor tyrosine kinase (RTK) family, which play important roles in proliferation and metastasis. We and others showed, that enhanced activation of ADAM17 reduces the effect of chemotherapeutic [4,8,9]. Since Cisplatin causes upregulation of ADAM17 leading to an increased shedding of AREG, we hypothesized that ADAM17 activation promotes EGFR activation, resulting in reduced apoptosis.

However, while *in vitro* and *in vivo* studies focusing on ADAM17 inhibition showed promising results [10], clinical trials using ADAM17 inhibitors demonstrated critical adverse drug effects limiting their clinical applicability. These effects were mainly caused by the multifunctionality of ADAM17, its ubiquitous expression, and its close similarity to other metalloproteases [11]. Therefore, a better understanding of ADAM17 downstream effectors as for example Cisplatin induced ligands and their receptors (RTKs) is essential to narrow down potential novel targets for downstream inhibition of ADAM17 signaling.

RTK inhibition is a proven concept in modern cancer therapy [12]. The number of indications for the treatment of solid tumors with individual RTK inhibitors, including breast, colorectal, lung and renal cell carcinomas, is growing steadily [12]. However, RTK inhibition is currently not a component of OC therapy despite being proposed by various studies [13]. RTKs have been shown to behave differently in planar and 3D cell culture leading to the question whether planar cell culture is sufficient as a model for RTK inhibition [14].

Based on our earlier findings that chemotherapy directly activates ADAM17 and thus its downstream RTKs, we re-evaluate the importance of RTK signaling in OC chemotherapy resistance. Therefore, we analyzed changes in RTK phosphorylation caused by Cisplatin-induced ADAM17 activation. For the identification of differentially regulated RTKs we used cell lines and primary cells before and after chemotherapy intervention. We found altered phosphorylation in members of the Epidermal Growth Factor Receptor (EGFR)-family, Hepatocyte Growth Factor Receptor (HGFR), and also in Insulin-like growth factor 1 receptor (IGF1R). As we confirmed IGF1R activation upon platinum-treatment in primary *ex vivo* patient material, we focused on IGF1R inhibition in the present study. Therefore, we tested combinatorial treatments of Cisplatin with the IGF1R inhibitor Linsitinib in planar cell cultures, spheroids, as well as organoids. Combinatorial treatment of Linsitinib and Cisplatin enhanced the Cisplatin effect significantly particularly in 3D-cultures. We therefore suggest, supplementation of platinum-based standard-of-care (SOC) chemotherapy with IGF1R inhibition for enhanced cytotoxic effects, especially in the cases of platinum-resistant OC cases.

## Results

### Screening of RTK phosphorylation reveals ADAM17-dependent receptor tyrosine kinase IGF1R

Inhibition of ADAM17 sensitizes ovarian cancer cells to Cisplatin treatment in 2D and 3D cell culture [4,5]. Due to the high toxicity of ADAM17-inhibition [15], we investigated whether downstream targets of ADAM17-signaling can be directly inhibited provoking a similar but more specific chemo-sensitizing effect, bypassing ADAM17. As RTK signaling involves a broad and interconnected network of kinases [16], we investigated the effects of directly targeting the downstream kinases ERK1 (MAPK3) and ERK2 (MAPK1) using SCH772984 and compared these with those of ADAM10 inhibition using GI254023X and dual ADAM10/17 inhibition using GW280264X in four OC cell lines. The effects of these inhibitors on Cisplatin sensitization were assessed by measuring relative caspase-3/7 activation following treatment with the inhibitors alone or in combination with Cisplatin (**Figure 1A**). Combinatorial treatment of Cisplatin with ADAM17 inhibitor GW 280264X (GW) significantly increased caspase activation in all OC cell lines. Similarly, inhibition of downstream signaling pathways via ERK induced chemosensitivity in all investigated OC-cell lines. The effects of ERK-inhibition were similar to ADAM17 inhibition by GW, thus suggesting, that defined RTKs, which are activated by ADAM17 and induce ERK activation are meditating this sensitization effects (**Figure 1A**).

**Figure 1:**
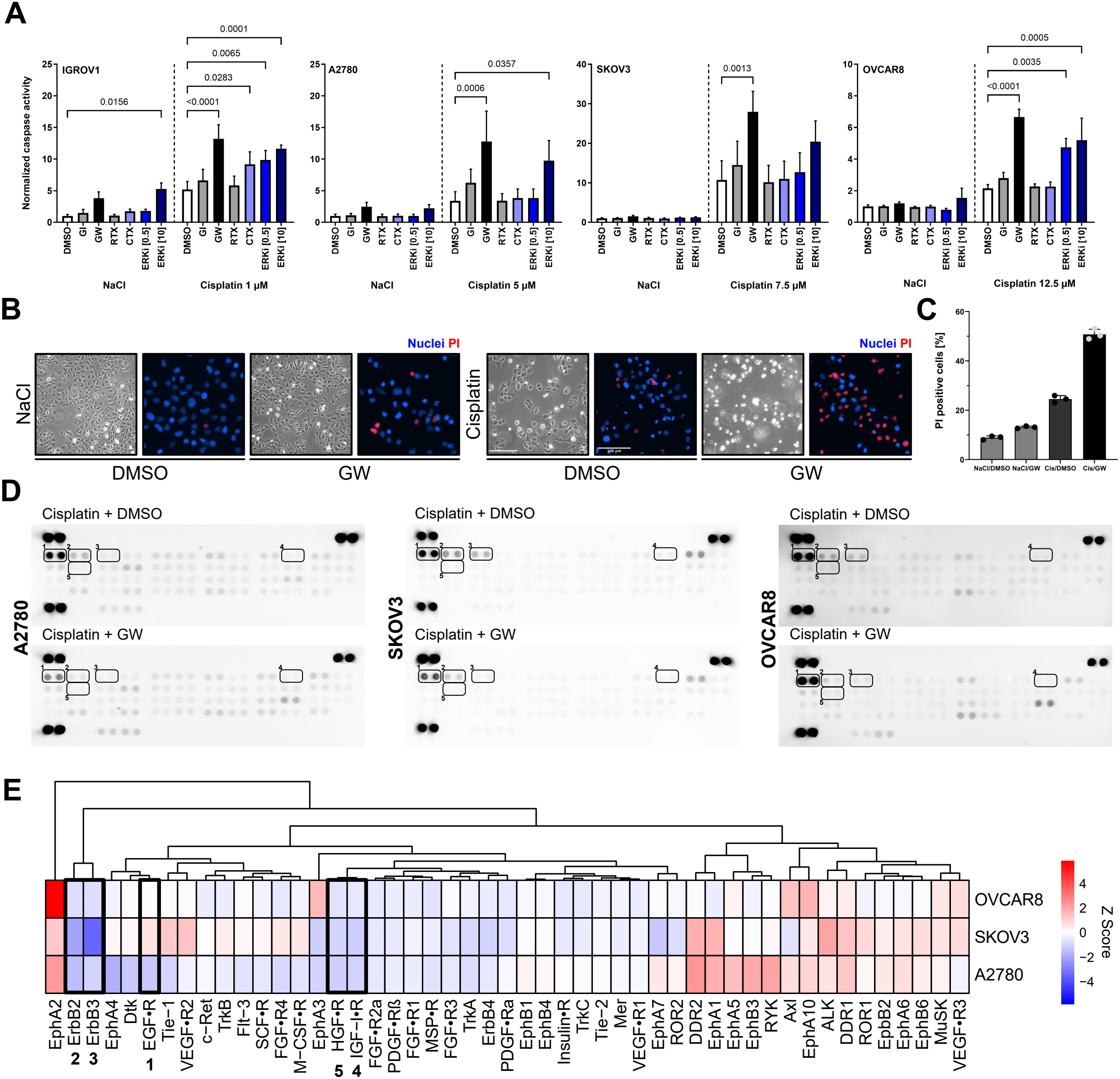
Inhibition of ADAM17 and disruption of downstream receptor tyrosine kinase signaling induces apoptosis in ovarian cancer cell lines. **A** OC cells were treated with indicated concentrations of Cisplatin and the following inhibitors/antibodies: 3 µM GI254023X (GI; ADAM10-selective inhibitor), 3 µM GW280264X (GW; ADAM10/17-selective inhibitor), 50 µg Cetuximab (CTX; anti-EGFR antibody), 50 µg Rituximab (RTCX; anti-CD20 antibody -neg. control to CTX), 0.5/10 µM SCH772984 (ERK1/2 inhibitor). Data show mean (± SEM) of ≥ 3 biological replicates. Statistical significance was tested with a One-Way ANOVA followed by Sidaks correction for multiple comparisons. B Representative brightfield/fluorescence images of OVCAR8 cells under treatment with Cisplatin and GW. C Quantification of PI positive cells in B. D Proteome Profiler Human Phospho-RTK Array membranes of the three ovarian cancer cell lines A2780, SKOV3, and OVCAR8 treated with 2.5 µM, 12.5 µM, and 12.5 µM Cisplatin, respectively, and 3 µM GW. E Row z-scaled, clustered heatmap of the quantified phosphorylation differences in C. The following receptor spots are highlighted: 1: epidermal growth factor receptor (EGFR); 2: receptor tyrosine protein kinase erbB-2 (ErbB2); 3: receptor tyrosine protein kinase erbB-3 (ErbB3); 4: insulin-like growth factor 1 receptor (IGF1R); 5: hepatocyte growth factor receptor (HGFR).

Thus, we further investigated the effect of one of the most common downstream receptors of ADAM17 activation, the EGFR. Importantly, in EGFR expressing cell line IGROV1 anti-EGFR antibody cetuximab, induced strong caspase activation in combination with Cisplatin, whereas rituximab (CD20), used as a negative control, did not provoke synergistic activity with Cisplatin. In the EGFR-negative cell line A2780, EGFR inhibition had no effect. These findings suggest that the combinatorial effect is not mainly mediated through the EGFR pathway, but that other RTKs may play an important role in overcoming chemotherapy resistance (**Figure 1A**). The effects of combined GW280264X and Cisplatin treatment on cell death were further confirmed by propidium iodide (PI) staining, which identifies cells with compromised plasma membranes (**Figure 1B,C**)

To specifically investigate the contribution of ADAM17 to Cisplatin-induced RTK signaling, we compared RTK phosphorylation in all four OC cell lines following Cisplatin monotherapy and combined treatment with Cisplatin and GW280264X using the Proteome Profiler Human Phospho-RTK Array. This analysis aimed to identify RTKs whose phosphorylation increased upon Cisplatin treatment and decreased upon ADAM10/17 inhibition (**Figure 1D**). Results indicated inhibition of ADAM17 by GW reduced receptor phosphorylation of ∼40% of the RTKs during combination therapy (**Figure 1D,E; Supplementary figure 1, Supplementary table 2**). Particularly promising were the RTKs of the ErbB receptor family, Erb-B2 Receptor Tyrosine Kinase 2 (ERBB2/HER2) and Erb-B2 Receptor Tyrosine Kinase 3 (ERBB3/HER3), with an average reduction of 65 % in all three cancer cell lines, as well as HGFR (−47 %), and IGF1R (−42 %) (**Figure 1D,E; Supplementary figure 1, Supplementary table 2**). This data suggests that chemotherapeutic sensitization is caused by a variety of different RTKs.

### Analysis of ex vivo-cultivated patient-derived cells pinpoints IGF1R as target for re-sensitization

To pinpoint specific targetable RTKs we investigated whether this Cisplatin-induced ADAM17-dependent phosphorylation of RTKs is also true for *ex vivo*-cultivated patient-derived cells. Therefore, we investigated whether RTK activation in primary OC cells differs between chemonaïve samples of primary tumor cells at initial debulking surgery (Prim) and material of the recurrent tumor (Rec) of the identical patient, collected 25 months after adjuvant platinum therapy. Using these samples, we pursued two key objectives: (a) to identify differences in *ex vivo* RTK phosphorylation profiles between matched primary (Prim, before chemotherapy) and recurrent (Rec, after chemotherapy) tumor samples from the same patient; and (b) to determine, as in the preceding cell-line experiments, which RTKs showed reduced phosphorylation upon ADAM10/17 inhibition in the recurrent tumor, potentially revealing therapeutic targets to overcome chemotherapy resistance. For this approach, primary and recurrent material from the same patient (UF164) were cultured, lysed and RTK phosphorylation quantified as described above (**Figure 2A**). The direct comparison of primary (Prim) and recurrent cells (Rec) showed 40% higher IGF1R phosphorylation in the recurrent tissue compared to the primary (**Figure 2A,C, Supplementary figure 1, Supplementary table 2**), while phosphorylation of ErbB3/HER3, HGFR and EphA4 increased by only 5 % each. For ERBB2/HER2, phosphorylation was even reduced by as much as 10 %, which was not in line with the results from the cell lines. The material from the recurrent tumor was then used to analyze the phosphorylation behavior after combined therapy with Cisplatin and GW (**Figure 2B,C, Supplementary figure 1, Supplementary table 2**). In contrast to the cell lines, phosphorylation of ERBB3/HER3, HGFR and EPHA4 was reduced by less than 30 % (**Figure 2B,C**), while a reduction of 50 % is observed for IGF1R and 67 % for ERBB2/HER2. IGF1R was the only RTK that showed both increased phosphorylation in the recurrent tumor sample and reduced phosphorylation upon ADAM inhibition in patient-derived material. It was therefore selected for further investigation.

**Figure 2:**
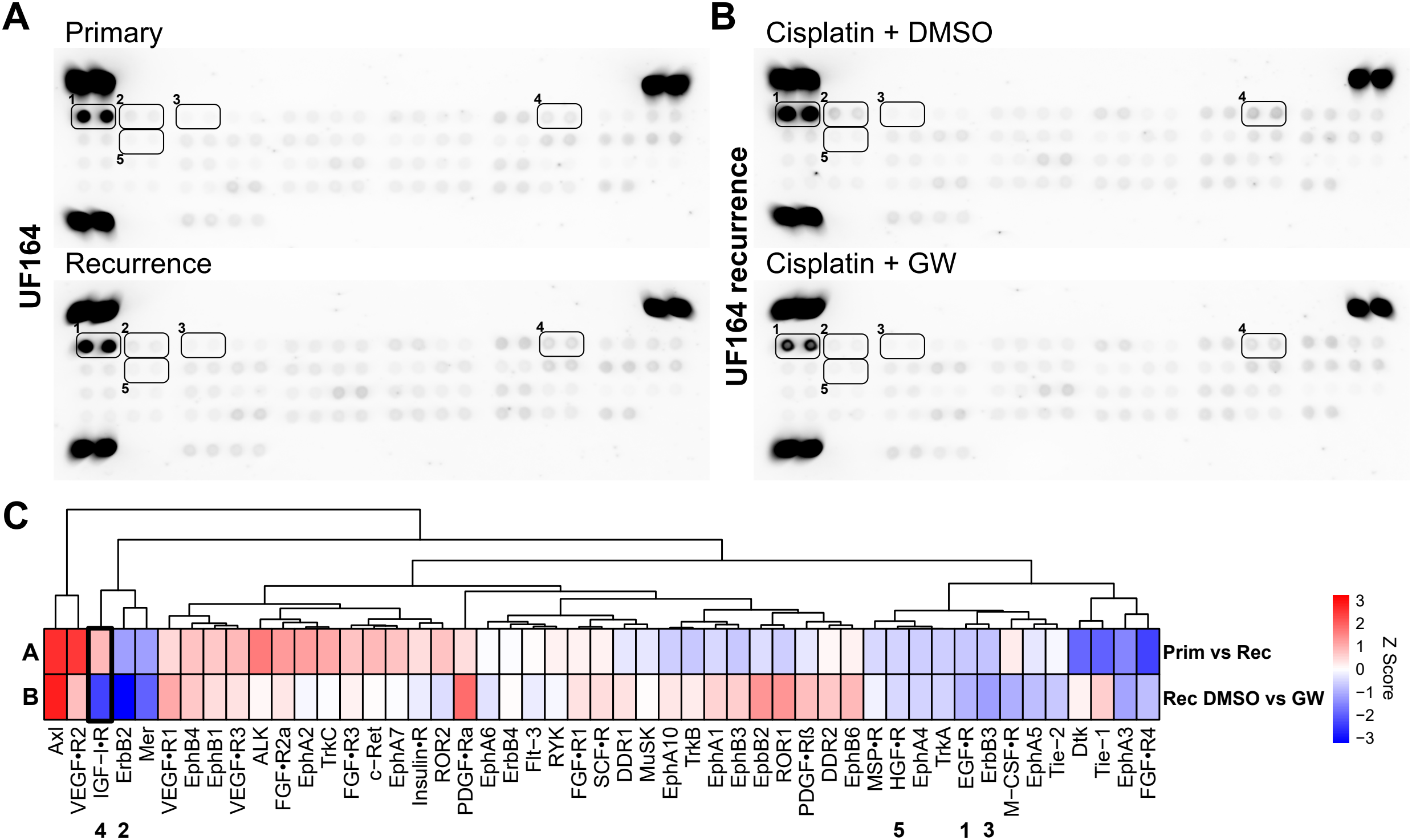
IGF1R is a key receptor-tyrosine kinase responsible for Cisplatin resistance in primary ovarian cancer cells. **A** Comparison of phosphorylation in primary cells of primary tumor and recurrence of ovarian cancer patient UF164 and **B** effect of ADAM17 inhibition by GW280264X during treatment with 15 µM Cisplatin in the recurrent tumor cells. **C** Clustered heatmap of the quantified phosphorylation differences in **A** and **B**. Scaled Z-scores per comparison are shown. The following receptor spots are highlighted: 1: epidermal growth factor receptor (EGFR); 2: receptor tyrosine protein kinase erbB-2 (ErbB2); 3: receptor tyrosine protein kinase erbB-3 (ErbB3); 4: insulin-like growth factor 1 receptor (IGF1R); 5: hepatocyte growth factor receptor (HGFR).

### IGF1R inhibitor Linsitinib sensitizes OvCa cells to Cisplatin in 2D cell culture

To investigate the effect of Cisplatin treatment on IGF1R abundance and phosphorylation, OVCAR8 cells were treated with increasing concentrations of Cisplatin, followed by Western blot analysis (**Figure 3A**). Protein analysis showed a Cisplatin-dependent increase of IGF1R full length (FL) abundance as well as IGF1R phosphorylation (pIGFR-beta = intracellular domain of IGFR). A strong activation of RTK dependent downstream signaling was demonstrated by strong ERK1/2 and AKT serine/threonine kinase (AKT) phosphorylation. PARP cleavage (cPARP1) indicates apoptosis, which is induced by increasing amounts of Cisplatin. Next, the functional relevance of this IGF1R increase during Cisplatin therapy was investigated. For this, OVCAR8 cells were treated with Cisplatin and Linsitinib, either alone or in combination (**Figure 3B,C**). After 48 hours, cell viability and caspase 3/7 measurements were performed. Addition of Linsitinib led to a reduction of the IC_50_ to Cisplatin from of 20.68 µM in monotherapy to 18.41 at a dose of 2.5 µM Linsitinib, to 13.28 µM at a dose of 12.5 µM Linsitinib, and to 1.842 µM at a dose of 25 µM Linsitinib (**Figure 3B**). Importantly, relative caspase activity was barely induced with Linsitinib alone but the combination with Cisplatin resulted in a significant increase in apoptosis (**Figure 3C**), especially using higher doses of Cisplatin (10 µM), which resulted in a 3-fold increase of caspase activation compared to either Cisplatin- or Linsitinib-only treatment. The combination of 10 µM Cisplatin and 25 µM Linsitinib resulted in an increase of caspase activity of 5-fold compared to Cisplatin-only treatment. These data implicate the importance of functional inhibition of IGF1R by Linsitinib as one of the essential RTKs mediating ADAM17-dependent Cisplatin induced RTK activation. However, relatively high concentrations of Linsitinib were required to induce this effect. Therefore, we extended these experiments to primary OC cells and more physiologically relevant OC models to pinpoint whether these effects are of clinical relevance.

**Figure 3:**
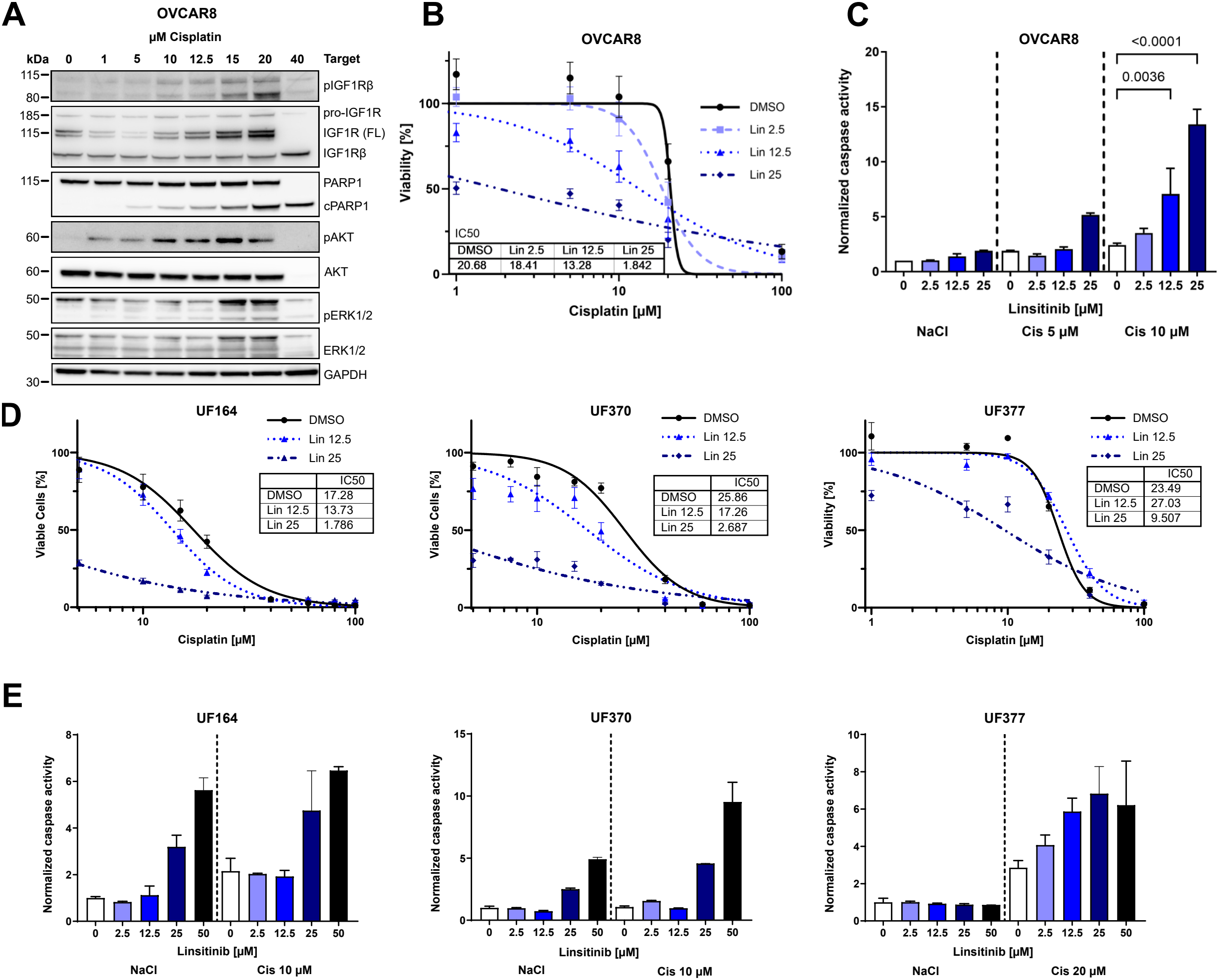
Inhibition of IGF1R with Linsitinib sensitizes commercial and primary ovarian cancer cells to Cisplatin treatment. **A** Representative western blot of OVCAR8 cells treated with the indicated concentrations of Cisplatin. Treatment with Cisplatin induces cleavage of PARP1, phosphorylation of AKT1, ERK1/2, and most importantly of IGF1R. **B** Normalized viability and **C** caspase activity of combinatorial treatment of OVCAR8 cells in 2D with Cisplatin and IGF1R inhibitor Linsitinib (Lin). The mean (± SEM) of ≥ 3 biological replicates is shown. Statistical significance was determined using a One-Way ANOVA with correction for multiple testing. Respective viability quantification **D** and caspase activity **E** in three primary ovarian cancer lines.

We therefore examined the sensitizing effect of Linsitinib to Cisplatin on three primary patient-derived OC cells (UF164rec, UF370 and UF377) including the UF164 (Rec), which we used for identification of RTK activation earlier (**Figure 3D, E**). Application of high doses of Linsitinib reduced cell viability in all three primary OC models (**Figure 3D**). Treatment with 25 µM of Linsitinib reduced cell viability by 25-75 %, with the smallest reduction observe in UF377 and the largest in UF164. Furthermore, titrations showed that the combined treatment with Linsitinib and Cisplatin increased efficacy of treatment compared to monotherapy with Cisplatin (**Figure 3D, E**). In UF164, the application of 25 µM Linsitinib decreased the IC_50_ by 90 % from 17.28 to 1.786 µM Cisplatin, in UF370 from 25.86 to 2.687 µM Cisplatin and in UF377 from 23.49 to 9.507 µM Cisplatin (**Figure 3D**). Consistent with these findings, caspase activity was increased by combinatorial treatment in all OC cell models (**Figure 3E**).

### Translational application of multiplex workflow confirms combinatorial effect of Cisplatin and Linsitinib in primary OC spheroids

Since 3D models show superior results for functional precision medicine in comparison to 2D, planar cell culture [9,17], we used a previously established 3D spheroid model multiplex workflow [4] to validate the 2D results using the same cell lines and primary cells (**Figure 4**). Live cell imaging confirmed a strong combinatorial effect using Cisplatin and 25 µM Linsitinib (green) in OVCAR8 cells. Quantification of cytotoxicity confirmed a 2-fold increase of 20 µM Cisplatin and 12.5 µM Linsitinib compared to either single Cisplatin treatment or sole Linsitinib application, underlining the importance of combinatorial treatment. Using 25 µM of Linsitinib in combination with Cisplatin resulted in a 3-fold increase of cytotoxicity compared to Cisplatin-only treatment (**Figure 4A**). These results were confirmed by evaluation of apoptosis. Caspase 3/7 activation revealed an ∼ 3-fold increase with a combination of 12.5 µM Linsitinib and Cisplatin compared to Cisplatin-only treatment and a ∼35-fold increase using 25 µM Linsitinib (**Figure 4B**). Importantly, sole Linsitinib treatment could not induce caspase activation, which is of critical clinical importance regarding the set-up and the combination of treatment strategies.

**Figure 4:**
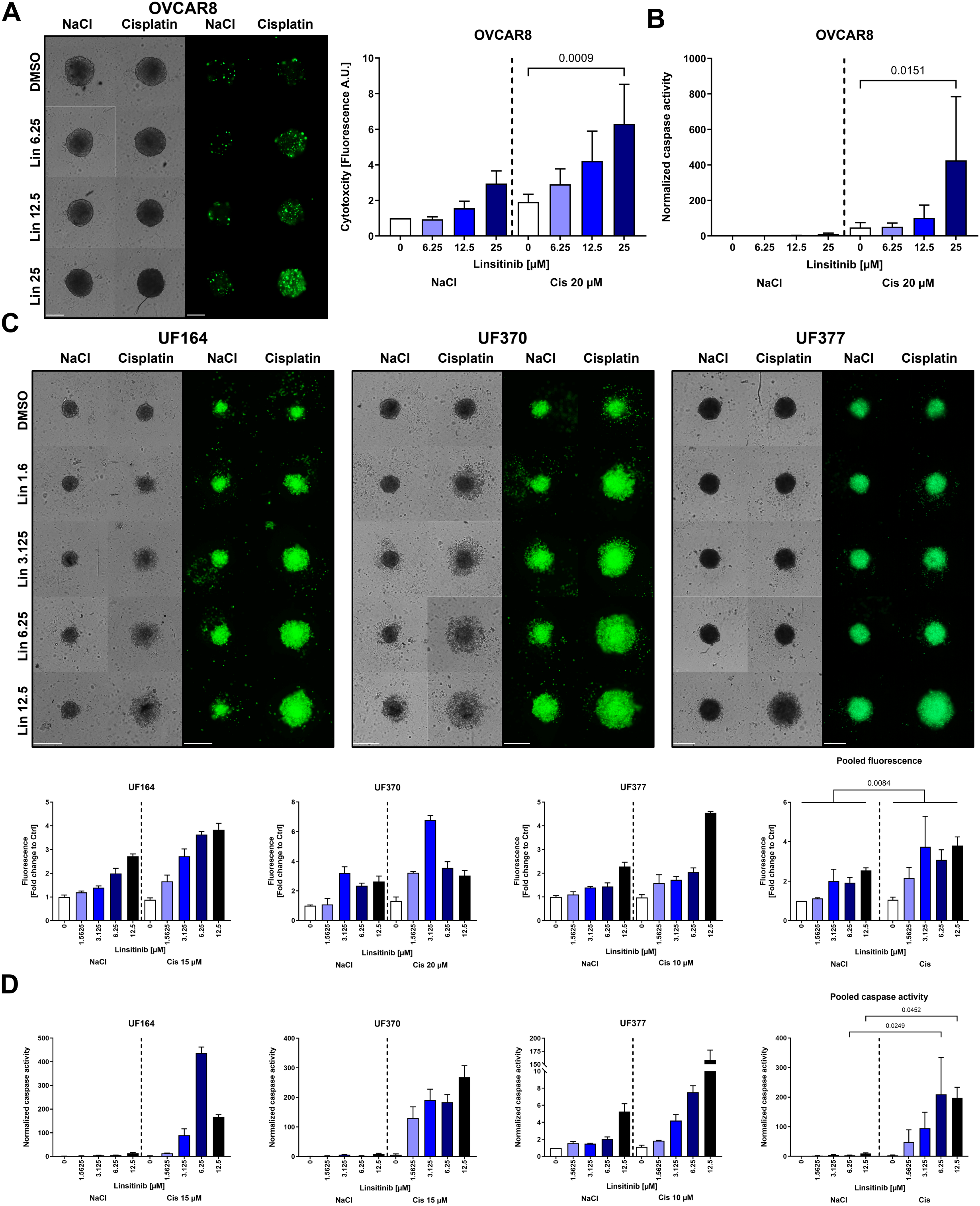
IGF1R inhibition potentiates in 3D spheroid cultures. Treatment of OVCAR8 spheroids A, B and primary ovarian cancer lines C, D with Linsitinib and Cisplatin leads to improved cytotoxicity as measured by Celltox Green. A, C and normalized caspase activity B, D after 48 hours. Scale = 250 µm.

Finally, we investigated whether the sensitizing effect of Linsitinib on Cisplatin treatment in planar primary cancer cells is also translatable to primary 3D cultures. All three patient-derived lines formed dense spheroids in suspension culture (**Figure 4C**). Live cell imaging showed an increase in cell death in combination treatment in comparison to monotreatment (**Figure 4C**). Consistent with the relative caspase activity, quantification of cytotoxicity confirms higher sensitivity of primary tumor spheroids to Linsitinib (**Figure 4C**). The combination with Cisplatin again led to increased cytotoxicity in all investigated Linsitinib concentrations and patient lines. Most strikingly, the effect of Linsitinib was prominent already using very low doses of ≤ 3.125 µM. Similarly, evaluation of caspase activity showed that Linsitinib alone did not induce apoptosis (**Figure 4D**). An initial trigger of apoptosis by Cisplatin strongly enhanced caspase activity together with Linsitinib compared to either Cisplatin- or Linsitinib-only treatment. This effect was evident at very low Linsitinib doses (1.56 µM) with the pronounced effect in UF164. The combination of 10 µM Cisplatin and 6.25 µM Linsitinib increased relative caspase activity 52-fold compared to 6.25 µM Linsitinib alone and 200-fold compared to 10 µM Cisplatin alone. Higher concentration of Linsitinib had only minor effects, suggesting that a minimal dose for blocking IGF1R activation is sufficient to overcome Cisplatin resistance mediated by ADAM17. Importantly, in a pooled analysis, the Linsitinib concentration could be reduced from 50 µM to 6.25 µM; an effect not observed in planar cell culture (**Figure 4D**).

### Bulk mRNA- and whole-exome-sequencing confirm organoids as a suitable model for long-term culture of OC

As FCS-based cultures of primary OC cells in the spheroid cultures is short lived, we next transferred our observation to an organoid model, which is of advantage when culturing patient-derived cells for longer time periods. Protocols for the establishment of organoids from OC tissues have been recently presented [18,19]. Using those protocols, we generated a total of 12 organoid lines from 10 patients (**Figure 5A, Supplementary table 1**). The organoids showed proliferative behavior as indicated by positive KI67 staining (**Figure 5B**). To compare overtake of mutations in oncogenes we analyzed the organoids by whole-exome sequencing (WES) and compared to the mutational landscape of the respective tumors or ascites. After filtering for functionally relevant mutations, all samples showed comparable mutational loads except for UF511 which accounted for ∼800 mutations (**Figure 5C, Supplementary figure 2**). Overtake of functional mutations from tissues to organoids was around 40% for all lines with tissue-only mutations accounting for a median of 20% and organoid-only mutations ranging between 80-200 of all detected mutations (**Figure 5D,E**). Notably, UF442Asc derived from ascites, showed lowest overtake of mutations into organoids despite the high mutational burden in the corresponding tumor samples, indicating sampling-bias of the ascites-derived starting populations rather than organoid-culture induced differences (**Figure 5C,D**).

**Figure 5:**
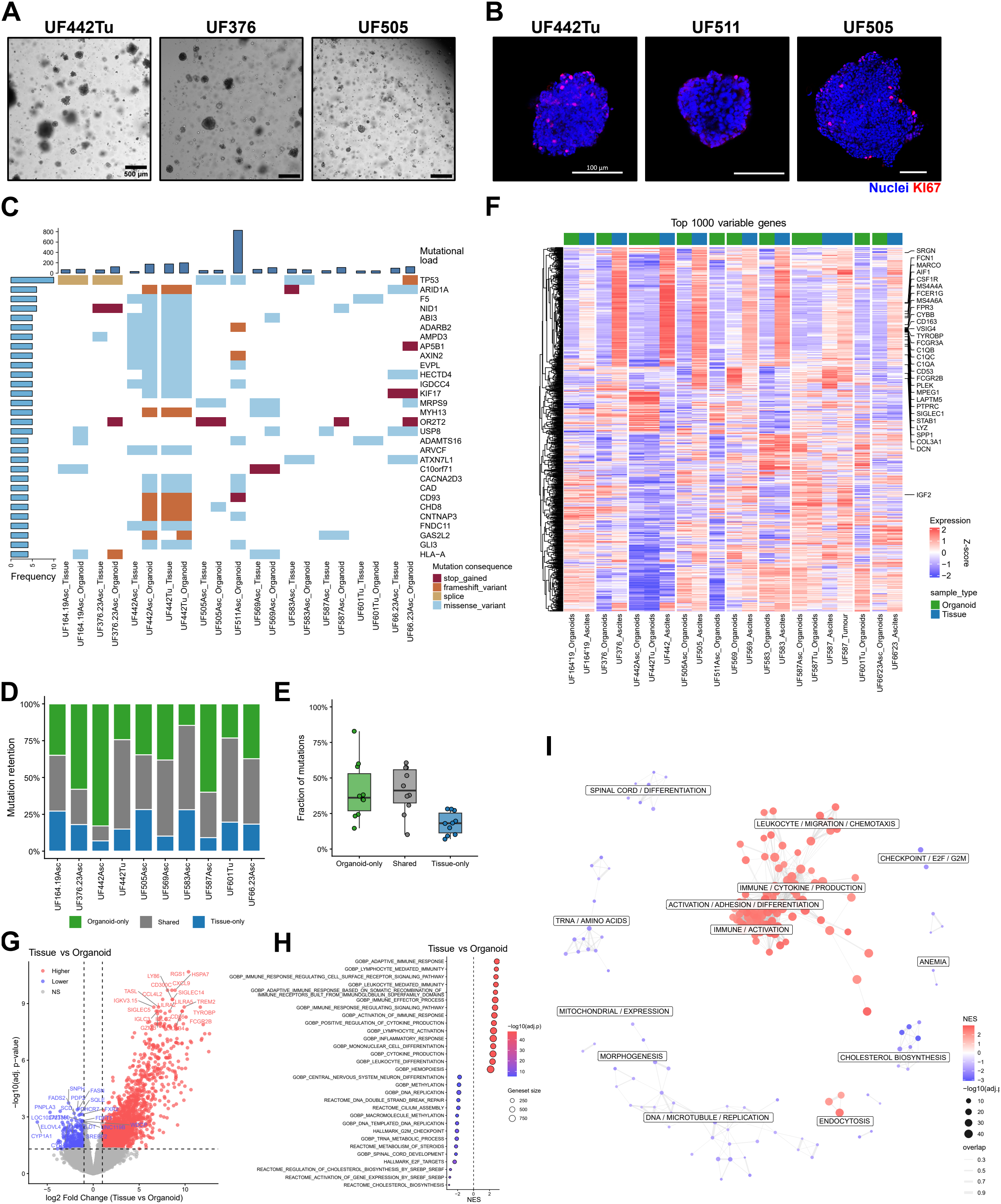
Bulk mRNA- and whole-exome-sequencing confirm organoids as a suitable model for long-term culture of ovarian carcinoma. **A** Representative brightfield and **B** immunofluorescence images of selected ovarian cancer organoid lines. Images show nuclei stained by Hoechst33342 (blue) and a KI67-specific antibody (red). Scale = 500 µm for brightfield images and 100 µm IF images. **C** Oncoprint plot showing Top50-most frequent mutations and mutational load per sample. **D** Mutation retention per patient and **E** overall. **F** Global heatmap of counts of the Top1000 variable transcripts grouped per patient. **G** Volcano plot of the comparison of differentially expressed transcripts enriched in Tissue vs Organoids. **H** Dot plot and **I** network of the results of a gene set enrichment analysis (GSEA) highlighting up- and downregulated pathways in tissue vs organoids.

To further compare the organoids with the tissue material used for their establishment, we analyzed global expression of transcripts by bulk mRNA-sequencing (RNAseq; **Figure 5F-I**). Clustering by PCA analysis showed differences of organoids and tissues were mainly encoded by PC1 while patient-related differences were shown by PC2 (**Supplementary figure 3A**). Organoids and tissue showed individual clusters of differentially expressed genes. Analysis of those clusters and the most variable genes showed that tissues were enriched for immune-related genes such as complement factors C1QB, C1QA, and C1QC, CSF1R, and CD53 (**Figure 5F,G**). Importantly, by comparing differences of tissues to the organoids by gene set enrichment analysis (GSEA) (**Figure 5H,I**) we found that mostly immunity-related pathways were upregulated in tissues. Contrary, in organoids gene sets related to cell cycle checkpoints, endocytosis, protein modifications, cholesterol biosynthesis, and RNA processing were enriched. In summary, these differences likely reflect model-specific features, including the absence of stromal compartment in the organoids (**Supplementary figure 3B**) and the high glucose and growth factor content of the organoid culture media. These factors may account for the observed differences and should be considered when interpreting results across models.

### OC organoids show high sensitivity to combinatorial treatment with Cisplatin and low doses of Linsitinib

After confirming the suitability of the organoids in our setup, we subjected the organoids to combinatorial treatment with Linsitinib and Cisplatin and assessed the effect on cell growth (via cell area) and cytotoxicity via live cell imaging and quantifications of ATP as a proxy for viability (**Figure 6A**). Live cell imaging confirmed pronounced effects of Cisplatin and Linsitinib on growth and cytotoxicity (**Figure 6B,C**). Three organoid lines, representing high sensitivity to Cisplatin (UF442, IC_50_: 2 µM Cisplatin), intermediate sensitivity (UF164, IC_50_: 10 µM Cisplatin), and resistance to Cisplatin (UF505, IC_50_: 60 µM Cisplatin) were treated with Linsitinib ranging from 1.6 to 12.5 µM and singular doses of 10 and 20 µM Cisplatin. Linsitinib led to a reduction of growth and enhanced cytotoxicity in all three organoid lines (**Figure 6B,C**). Correspondingly, the addition of 10 and 20 µM Cisplatin had increasing effects on the three lines (**Figure 6C,D**). UF442 showed a strong reduction of 90% in viability after addition of 10 µM Cisplatin, while the responses of UF164 and UF505 were lower with ∼50% and 20%, respectively. Conversely, Linsitinib showed strong effects beginning at 1.6 µM with minimal additive effects for higher concentrations in all three lines. Globally, combinatorial treatment with Cisplatin and minimal doses of Linsitinib significantly reduced viability in all established organoid lines, enhancing cytotoxicity predominantly in sensitive and intermediate sensitive organoids but less in Cisplatin resistant organoids, where Linsitinib alone provoked the strongest effect (**Figure 6E**). Clustering of responses to the treatment revealed three distinct response patterns: Organoid lines resistant to Cisplatin and Linsitinib (C1, red), lines highly sensitive to Cisplatin (C2, blue), and lines highly sensitive to Linsitinib (C3, grey). Most importantly, the combination of both drugs improved the effect on viability in nearly all of the organoid lines even at minimal doses as low as 1.6 µM Linsitinib (**Figure 6E**).

**Figure 6:**
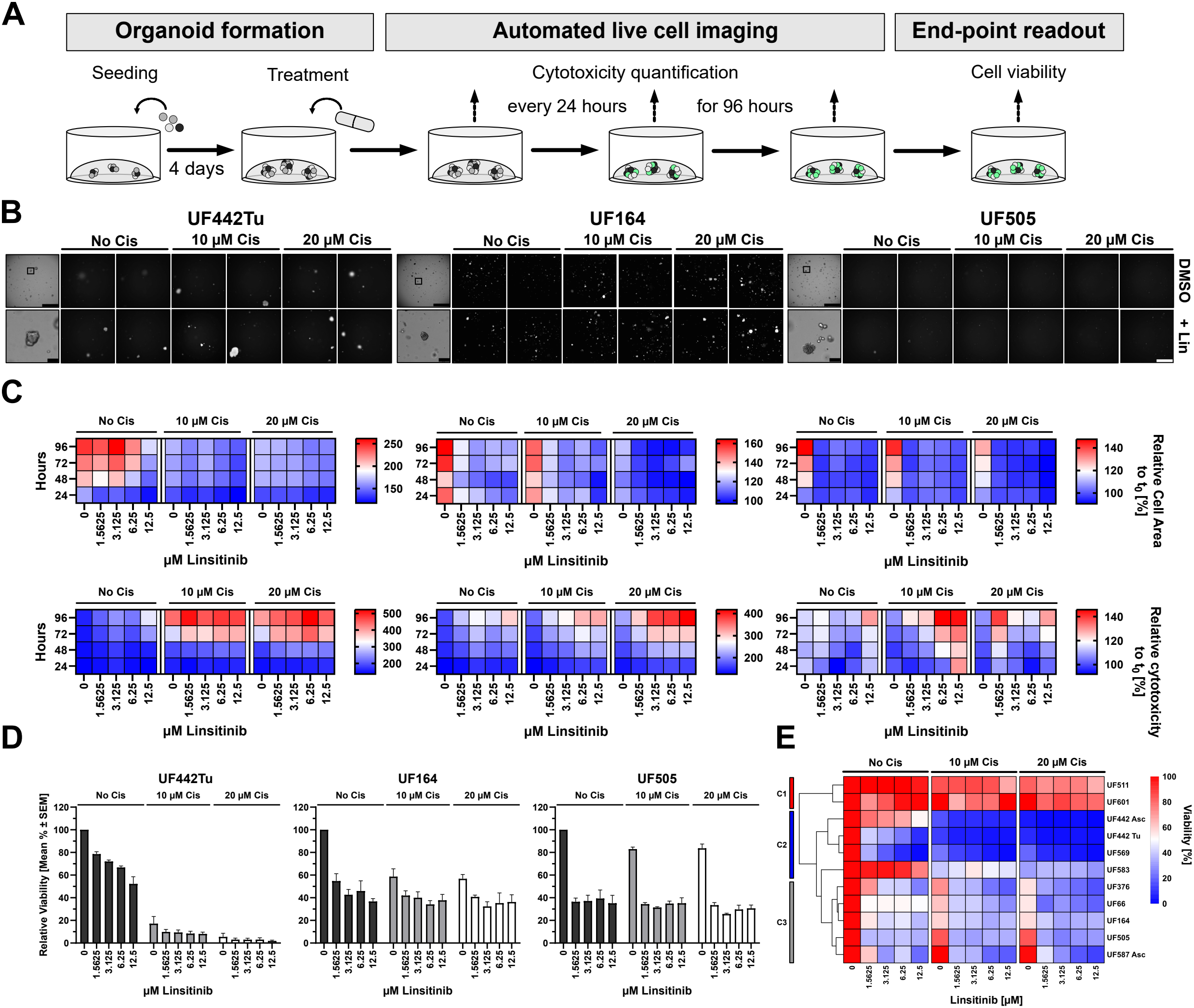
Primary ovarian cancer organoids show patient specific sensitivities to Linsitinib inhibition. **A** Schematic overview of the workflow for the chemotherapeutic treatment of the organoids. **B** Representative images of organoids treated with Cisplatin and 1.6 µM Linsitinib after 96 hours. Brightfield overview, zoom-in, and false color fluorescence images are shown. **C** Heatmaps of the quantification of the cell area and cytotoxicity of the organoids in **B** over a time course of 96 hours relative to t_0_ using automated live cell imaging. Scale = 1000 µm in the overview images and 100 µm in the zoom-in. **D** Quantification of the viability of three organoid lines depicted in **B** and **C**. **E** Clustered heatmap of the normalized viability under combinatorial treatment of Cisplatin and Linsitinib of all organoid lines are shown. Different clusters are visible: Organoid lines resistant to Cisplatin and Linsitinib (C1, red), lines highly sensitive to Cisplatin (C2, blue), and lines highly sensitive to Linsitinib (C3, grey). All data shows mean (± SEM) of ≥ 2 biological replicates per organoid line. Asc = ascites-derived. Tu = tumor-derived.

### Treatment with minimal doses of Linsitinib significantly enhances the effect of platinum-based chemotherapy

After confirming that minimal doses of 1.6 µM Linsitinib were sufficient to induce significant effects on tumor cell growth and cytotoxicity in OC organoids, we aimed to determine the effect of Linsitinib supplementation on effective doses of platinum-based chemotherapy. We thus titrated Cisplatin with and without a stable dose of 1.6 µM of Linsitinib using the same organoid setup from before. Starting with the three representative organoid lines we confirmed the effect on cell growth and cytotoxicity as measured by live cell imaging when Cisplatin and Linsitinib were added together (**Figure 7A**). Consistently, end-point viability was reduced for all three organoid lines when Linsitinib was supplemented (**Figure 7B**). Globally, combinatorial treatment with both drugs had a significant effect on most organoid lines and led to reductions in end-point viability (**Figure 7C**). Combinatorial treatment of Cisplatin and Linsitinib led to a median reduction of 30 % of relative cell area and thus growth of organoids at low doses of 2.5 µM Cisplatin and 1.6 µM Linsitinib (**Figure 7D**). Relative cytotoxicity was significantly increased by a median of 45% at doses as low as 1 µM Cisplatin and 1.6 µM Linsitinib (**Figure 7E**). Most importantly, the median IC_50_ to Cisplatin was reduced from 16.025 µM in monotreatment to 1.296 µM in combinatorial treatment (**Figure 7F**) leading to a median drug-reduction index (DRI) of 10.66 (**Figure 7G**). Notably, only three lines – UF601, UF569 and UF583 – showed a DRI > 2 indicating no, or small, additive effects of combinatorial therapy. UF601 and UF583 are both not derived of high-grade ovarian cancer but cancer of unknown progeny (CUP, UF583) and mesonephric-like adenocarcinoma (MLA, UF601 [20]). The other, UF569 had IC50s of 0.152 µM in monotreatment and 0.488 µM Cisplatin in combinatorial treatment indicating high sensitivity to both treatments.

**Figure 7:**
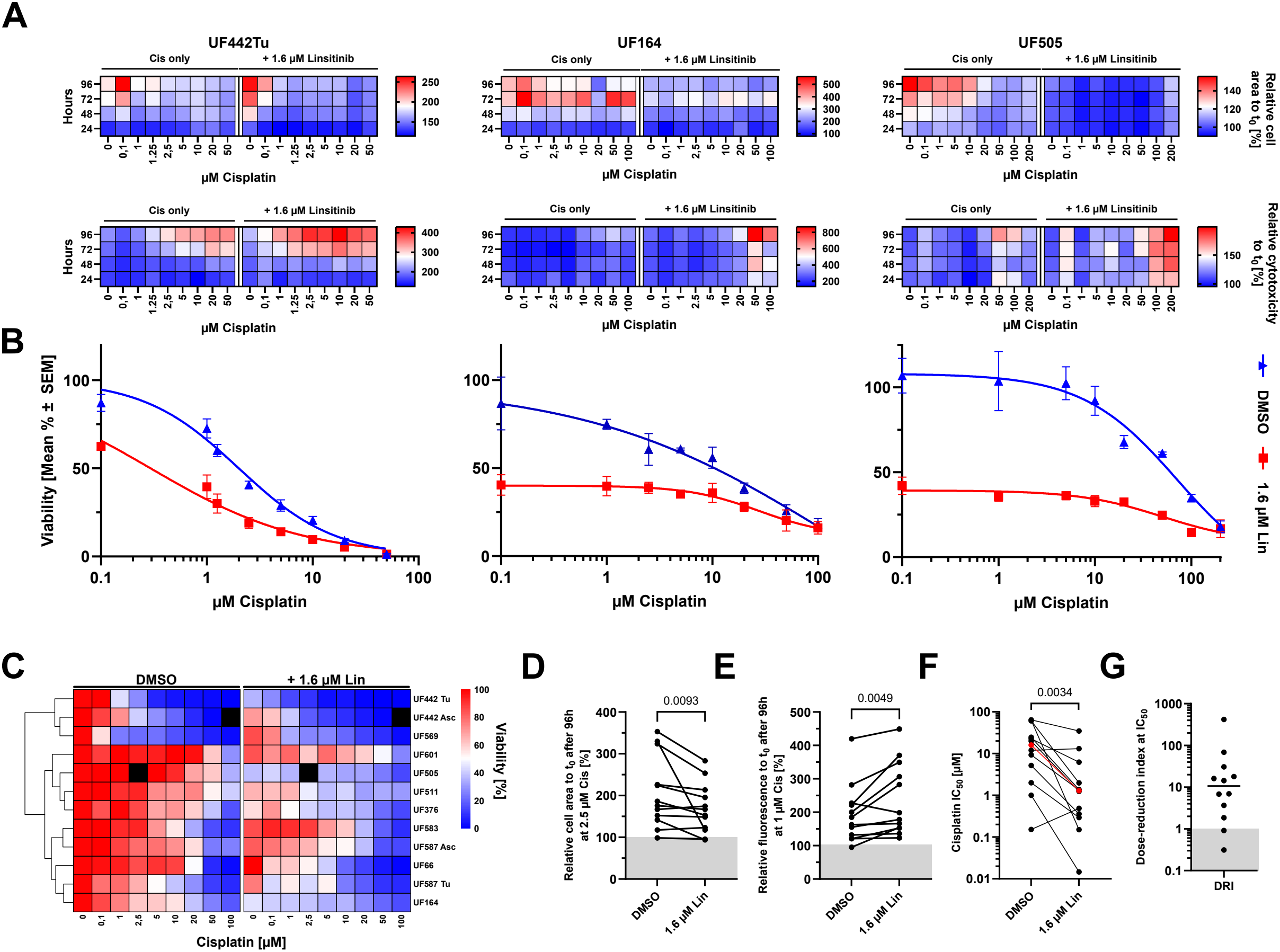
Primary ovarian organoids are sensitized to Cisplatin by Linsitinib treatment. A Effect on growth and cytotoxicity of combinatorial treatment of Cisplatin and Linsitinib in three representative organoid lines over a time course of 96 hours relative to t_0_ using automated live cell imaging. B Dose-response curves for IC_50_ calculations of the effect on combinatorial treatment of three representative organoid lines and **C** heatmap showing the combinatorial effect on viability for all included organoid lines. Effects on **D** growth at 2.5 µM Cisplatin and **E** cytotoxicity quantified using CellTox Green at 1 µM Cisplatin after 96 hours indicating significant increase in Cisplatin potency by combinatorial treatment. Supplementation of Linsitinib leads to a significant reduction in **F** IC_50_ as indicated by the **G** drug reduction index ≥ 1. Data shows mean (± SEM) of ≥ 2 biological replicates per organoid line. Black boxes in heatmaps **C** indicate missing concentrations for this line. Statistical testing in **D, E, F** was performed using a Wilcoxon matched-pairs signed rank test. Red dots and line in **F** indicate the median of all 12 tested organoid lines.

In summary, we could improve our model system with the introduction of organoids as a long-term model of OC and show that already low doses of Linsitinib can significantly improve platin-based treatment efficacy. These results increase our understanding of the interactions with RTKs and implicate that the most promising application of ADAM17-downstream inhibition is in cells undergoing development of chemoresistance.

## Discussion

OC patients still suffer from poor prognosis predominantly caused by resistance to standard-of-care platinum-based chemotherapy. We have earlier shown that the metalloprotease ADAM17 shapes this resistance via cleavage of RTK ligands such as AREG and HB-EGF [4,5]. As ADAM17 inhibition in patients proved to be associated with high toxicity [11], we have therefore focused on ADAM17 downstream factors to identify ADAM17-dependent targetable mediators. Using defined 2D and 3D-cell culture models including *ex vivo* patient material, we could narrow down the potential ADAM17 downstream targets to members of the EGFR-family, HGFR, and IGF1R. Inhibition of IGF1R with the small molecule inhibitor Linsitinib enhanced the effect of platinum-based chemotherapy in commercial cell lines and primary OC-derived cells.

In line with previous findings, inhibition of EGFR-family receptors provoked a combinatorial effect together with Cisplatin-only in some cases [21,22]. In our study, only IGROV1 of four investigated cell lines mediated chemotherapy resistance through EGFR signaling [23], suggesting that also other RTKs are essential to mediate resistance [24]. We could prove, that upon Cisplatin treatment IGF1R protein abundance as well as phosphorylation was increased and resulted in ERK and AKT activation. The results overlap with reports describing that RTK activation and especially of IGF1R is an early chemoresistance mechanism [16,25].

Importantly, clinical trials of Linsitinib monotherapy have so far failed to demonstrate meaningful efficacy in unselected populations. Inhibition of IGF1R by Linsitinib has so far plagued by short median half-life with 2.4 hours leading to administration of high doses to increase plasma concentrations [26], while lower doses of 150 mg twice daily were well tolerated but did not improve clinical outcomes in locally advanced or metastatic adrenocortical carcinoma in comparison with placebo [27]. The phase III GALACCTIC trial showed no improvement in overall or progression-free survival despite one-fifth of Linsitinib-treated patients had disease stabilization at 4 months [27]. A phase II study of ganitumab monotherapy in recurrent platinum-sensitive ovarian cancer likewise yielded an objective response rate of only 8.2 % [28]. These findings suggest that patient selection based on tumor type or receptor expression alone may be insufficient to identify patients likely to benefit from IGF1R inhibition, supporting the evaluation of functional testing to guide treatment selection. Subsequent studies similarly failed to establish broad efficacy of Linsitinib monotherapy in other solid tumors [29,30]. Collectively, these findings suggest a limited activity of IGF1R inhibitor monotherapy and provide a rationale for investigating functional stratification and combination treatment strategies.

The efficacy of inhibition of the IGF pathway in combination with platin-derivates has been described by others. Weiwei et al. [31] and Du et al. [32] both show that inhibition of IGF1R via various approaches resensitizes cells to platin-based therapy, while Fang et al. describes the synergy of Cisplatin and Linsitinib for esophageal squamous cell carcinoma [33]. Others describe the efficacy of IGF1R inhibition and PD-1 blockade in a mouse model of OC [34]. In contrast to preclinical studies supporting platinum sensitization through IGF1R/IR inhibition, the addition of Linsitinib to weekly paclitaxel did not improve clinical outcomes in patients with platinum-resistant/refractory ovarian cancer [35]. In patients, Linsitinib has so far been combined with erlotinib- or taxanes-only, and maintenance Linsitinib plus erlotinib after platinum-based chemotherapy improved neither progression-free nor overall survival [36]. These studies together with our results strengthen the importance of patient stratification after chemotherapeutic treatment with regard to chemoresistance profiles. Thus, for intermediate platinum-resistant patients combinatorial treatment strategies using Linsitinib together with platinum-based therapy would be beneficial, whereas in highly platinum resistant patients, sole Linsitinib application might be sufficient, based on our preclinical patient stratification data. To best of our knowledge these stratification strategies were not applied in earlier studies, thus suggesting a novel and innovative strategy in the era of functional precision medicine.

The limited predictive value of molecular markers for tumor response has driven growing interest in functional testing of patient-derived tumor material over recent decades, particularly in the context of personalized medicine. However, the suitability of 2D cell culture models for these purposes remains debated [17,37,38] and 3D culture systems are increasingly being used as alternatives to conventional monolayer cultures. In our study, combinatorial effects were observed in both planar and 3D culture. Particularly the effective dose to introduce combinatorial effects was much lower in 3D compared to 2D models. These results are of major importance as drug concentrations used in clinical phase II trials (150 mg dose Linsitinib, which yields in peak plasma concentrations of roughly 4 µM (33)) were in a similar and even lower range in our 3D models, supporting the potential clinical relevance of our model systems.

Others have reported on decisive functional differences with a stronger impact of RTKs on downstream kinases comparing 2D and 3D cell culture [14]. We could show pronounced impact in two independent 3D models of OC indicating that effects may be due to functional differences instead of technicalities of culture conditions. Spheroid and organoid testing thus appears better suited than planar culture for defining effective concentrations of RTK inhibitors. In hindsight of our results, we therefore propose the usage of 3D cell culture models or *in vivo* models when researching RTK signaling. Moreover, platinum-resistant cultures were extremely sensitive to Linsitinib treatment suggesting and supporting the already known importance of IGF1R in chemoresistance of OC [39].

Our findings indicate that targeting the IGF1R-axis to overcome resistance to platinum-based chemotherapy requires careful patient-stratification, and that patient-derived 3D models may help identify patients most likely to benefit from this strategy. We highlight the efficacy of low-doses of Linsitinib in combinatorial treatment with Cisplatin on 3D models of OC. Although clinical trials of IGF1R inhibitors have not met initial expectations, our data support further investigation of low-dose Linsitinib and other IGF1R-targeted strategies in combination with platinum-based chemotherapy as potential therapeutic approaches for high-grade ovarian cancer.

## Material & Methods

### Cell Culture and Isolation of Primary Cells

OC cell lines IGROV1 (RRID:CVCL_1304), A2780 (RRID:CVCL_0134), OVCAR8 (RRID:CVCL_1629), and SKOV3 (ATCC, HTB-77; RRID:CVCL_0532) were cultured in RPMI-1640 medium (Biochrom) including 2 mM L-glutamine (Sigma-Aldrich), penicillin/streptomycin (Gibco), and 10% fetal bovine serum (Gibco) at 37 °C and 5% CO2 in a humidified incubator.

Primary cells were obtained from advanced-stage OC patients undergoing routine surgery. The study was approved by the ethical committee of the medical faculty of the Christian Albrechts University Kiel under ethical approvals D488/23 & 631/24. Primary cells from tumor were isolated using established protocols [4]. To isolate primary epithelial ascites cells, ascites fluid was centrifuged (300 x *g*, 10 min). Cells derived from ascites were cultured in tissue culture flasks, expanded, and utilized for experiments at passages ranging from P1 to P4 upon achieving 75% confluence. Patient characteristics are listed in *Supplementary table 1*. Mycoplasma contamination was routinely investigated for all cells using MycoAlertTM (Lonza, #LT07). All cell lines were authenticated by short tandem repeat (STR) DNA profiling analysis.

### Treatment and Quantification of Treatment Response

For 2D assays, 5000–10,000 cells were seeded into 96-well plates (Corning Costar, #3903) as described before [9]. The next day, the ADAM10 inhibitor GI254023X (Aobious, #3611; 3 μM) or the ADAM10/ADAM17 inhibitor GW280264X (Aobious, #3632; 3 μM) [40] and the respective concentrations of Cisplatin (obtained from the Clinic Pharmacy Services, UKSH, Campus Kiel) were added. After 48 h of incubation, supernatants were removed and stored at −20 °C for subsequent ELISA quantification. Next, the Multiplex Assay ApoLive-Glo (Promega, #G6411) was performed as described in the manufacturer’s instructions with a microplate-reader (Sparks, Tecan). Propidium iodide positive cells with Hoechst33342 counterstain were automatically quantified using the ‘Virtual cytoplasm (1F) [2 channels]’ using the YT -software (SYNENTEC).

For 3D assays, 1500-4000 cells were seeded in ULA black-transparent 96-well plates (Corning, #4520) as described before [9]. CellTox Green cytotoxicity (Promega) stain was added in a final dilution of 1:2000 and imaged using the NYONE Scientific and the following settings: Ex: Blue (475/28 nm); Em: Green (530/43 nm). For cytotoxicity quantification, the CellTox Green signal within the spheroid was analyzed using the ‘Spheroid quantification (1F)’ application in YT-Software. Endpoint viability and caspase 3/7 measurements were performed after 48 h of treatment using two different luminescent assays. For quantification of viability, the RealTime-Glo MT Cell Viability Assay (Promega) assay was applied and quantified 1 h after incubation at 37 °C using Infinite 200 (Tecan). Next, the Caspase-Glo 3/7 Assay (Promega) was used at RT.

### Proteome Profiler Human Phospho-RTK Array

The Proteome Profiler Human Phospho-RTK Array Kit (R&D Systems) was performed following manufacturer’s instructions. To harvest proteins, cells were seeded in T75 cell culture flasks. 24 hours after seeding, the cell cultures were treated with GW280264X (Aobious, 3 μM), or an equivalent amount of DMSO (Sigma-Aldrich), and Cisplatin (UKSH clinics, Kiel) was added at a concentration around the IC50 (OVCAR8: 12,5 µM; SKOV3: 12,5 µM; UF-164Asc: 15 µM). The cell culture was then incubated at 37° C for an additional 48 hours before harvesting the cells on ice. For quantitative protein determination, the DCTM Protein Assay Kit II (Bio-Rad) was performed according to the manufacturer’s instructions. To quantify the RTK membranes, ImageJ software [41] was used to determine the mean average gray intensity of the paired, antibody encoded RTK spots, and the ratio was calculated.

### Immunoblotting

For western blotting, cells were harvested, pelleted, and washed with ice-cold PBS. All cells were lysed in Lysis buffer containing 50 mM TRIS (pH 7.5), 2 mM EDTA (pH 8), 150 mM NaCl, 1 % (v/v) TRITON-X-100, 1 % (v/v) IGEPAL (NP40), 1 mM NaF, 1 mM Orthovanadat (Na_3_VO_4_) and 1x Phosphatase Inhibitor Cocktail (Thermo, 78428). After assessing the protein content using the DC Protein Assay Kit II (BioRad) samples were diluted with NuPAGE LDS buffer containing 50 mM DTT (Thermo). Samples were boiled at 70 °C for 10 min. Samples were run on Tris-Bis gels for 1.5h at 200 mA and 30 µg of protein per condition was blotted onto 0.45 μm PVDF-Membranes (Merck Millipore) using standard techniques. The membranes were blocked for 1 hour in 5% BSA in TBST and incubated with primary antibodies overnight. After three washing steps, membranes were incubated with respective peroxidase-conjugated secondary antibodies and signals were detected using chemiluminescence with a ChemiDoc MP Imaging System (BioRad). Antibodies and dilutions are listed in **Supplementary table 3**.

### Organoid establishment and maintenance

Organoids from tissues were established following the protocols from Trillsch*, et al.* [19]. From ascites, primary cells were washed with DPBS, spun down at 300 x *g* at 4°C for 5 min, and directly seeded in Matrigel. OC medium (OCM; Advanced DMEM/F-12 (Gibco) supplemented with 10 mM HEPES (Capricorn), 1% GlutaMax (Gibco), 1% Pen/Strep (Biochrom), 1x NCS21 Neuronal Supplement (Capricorn), 1x N2 (Capricorn), 10 ng/mL human EGF (Peprotech), 1.25 mM N-acetyl-L-cysteine (Sigma), 0.5 μM TGF-β receptor kinase Inhibitor IV (A83-01, Cayman Chemicals), 10 μM ROCK inhibitor (Y-27632, Cayman Chemicals), 10 mM nicotinamide (Sigma), and 10 ng/ml BMP2 (Qkine) was added after 30 min and cell were monitored with medium changes every 3-7 days until growth was observed. Patient characteristics are listed in **Supplementary table 1**.

Organoids were maintained by regular passage every 5-21 days depending on the organoid line as described before [42]. In short, cells were harvested by scratching of Matrigel domes with a P1000 pipet tip and collected into a 15 ml tube with Advanced DMEM/F-12. Cells were spun down at 500 x g at 4°C for 5 min, supernatant was removed, and cells were incubated for 5-7 min with TripLE Express (Gibco). Afterwards, organoids were mechanically disrupted by up-and-down pipetting with a syringe with 18G gauge. Then, cells were washed with Advanced DMEM/F-12, pelleted, resuspended in Matrigel and seeded into a new 24-well plate. Medium was exchanged once a week.

### Organoid whole mount immunofluorescence assays (IFAs) and microscopic analyses

Brightfield microscopic images were taken using a NYONE Scientific imager and exported using YT Software (all SYNENTEC). Scale bars were added using FIJI [41]. For fluorescent microscopy, organoids were processed as described before [43]. Images were taken using a confocal laser scanning microscope 880 microscope (Zeiss), equipped with Plan-Apochromat 20x/0.8 M27 and analyzed with ZEN blue software (v3.11). Antibodies and dilutions are listed in **Supplementary table 3**.

### Chemotherapeutic treatment, live cell imaging and viability assays of organoids

Live cell imaging was performed as previously described [9,44,45]. 8 wells of ovarian cancer organoids were harvested per 96-well treatment plate from routine cultures as described above. After mechanical and enzymatic disruption, cells were seeded in Matrigel drops into a Costar Flat White Clear Bottom 96-well plates (Corning, 3903). Cells were grown for another 4 days and then inhibitors and Cisplatin were added in the described dosages in OC organoid medium with 0.5x CellTox Green. Plates were transferred to the CELLAVISTA 4 automated cell imager in combination with the SYBOT X-1000 with CYTOMAT 2 C-LiN system or a NYONE Scientific imager (all SYNENTEC) and imaged every 24 hours for a total of 4 days. Cell area and green fluorescence data (Avg. Fluo Int) of CellTox green was extracted afterwards with the YT-Software using the ‘Spheroid Quantification (1F)’ application.

After live cell imaging, supernatant was removed and the CellTiter-Glo 3D Cell Viability Assay (Promega) was performed following manufacturer’s instructions. Well contents were mixed and allowed to stabilize at RT for 60 min. Afterwards, luminescence was detected using a Sparks plate reader (Tecan). A detailed summary of all included protocols is available in Brauer*, et al.* [45].

### Nucleic acids extraction, RNA-, and whole-exome-sequencing

Organoids were harvested, pelleted, and washed with ice-cold PBS as described before [44]. Matrigel was removed by incubation with cell-recovery solution (Corning) for 90 min at 4°C. Nucleic acids were isolated with the AllPrep DNA/RNA Kit (Qiagen). Purity assessment and quantification of nucleic acids was performed using a Nanodrop 2000 (Thermo).

Sequencing was performed by Novogene Germany on a NovaSeq X Plus (PE150). RNA sequencing was performed via poly A enrichment with > 20×10^6^ reads per sample. Whole-exome sequencing (WES) was performed using the TWIST 2.0 WES kit with an average sequencing depth of ∼ 100x.

### Sequencing and bioinformatic analysis

Sequencing was performed by Novogene Germany and the Competence Centre for Genomic Analysis (CCGA) Kiel. The details of the bioinformatic analysis are summarized in the **Supplementary Methods.**

### Use of artificial intelligence

Bioinformatic analyses and workflow development for sequencing data were assisted using ChatGPT based on the GPT-5.5 large language model (OpenAI; accessed March to October 2026), including support for code generation, command-line troubleshooting, pipeline optimization, and interpretation of intermediate analysis outputs. All generated code and analytical recommendations were manually reviewed and validated by the authors prior to use and publication.

### Statistical analysis

Basic calculations were performed using MS EXCEL 2019 (Microsoft). Figures were plotted using Prism 11.0.0 (GraphPad) or R 4.5.2 [46]. P values ≤ 0.05 were considered statistically significant. The panel composition and annotations were created using Affinity Designer 2.5 (Serif).

## Acknowledgements

We thank Finja Grundt, Frauke Grohmann, and Catharina Verkooyen for their excellent technical support. We thank all other involved colleagues from the Department of Gynecology and Obstetrics at the University Hospital Schleswig-Holstein in Kiel for the provision of tissues. We thank PD Dr. Marcus Lettau, Prof. Dr. Dirk Schmidt-Arras and Dr. Ulf Geisen for scientific input and Dr. Reinhild Geisen, Dr. Anna Willms, Dr. Berivan Mansuroglu and the whole SYNENTEC team for the provision of the automated imaging system and technical assistance throughout live cell imaging. This work was supported by the medical Bioinformatics Platform (medBIP), University Medical Center Schleswig-Holstein (UKSH), Kiel. Bioinformatics analyses were carried out as part of collaborative research efforts under the guidance of medBIP. We acknowledge help from Gudrun Kliem from FG16 at the Robert Koch-Institute in Berlin with the quality control of the conditioned media used in organoid experiments.

## Ethics Statement

This research was approved according to the Declaration of Helsinki by the Institutional Review Board of the University Medical Center Schleswig Holstein, Campus Kiel (488/23 & D631/24). Written informed consent was obtained from all patients.

## Availability of data and materials

All sequencing data has been deposited at the European Genome-phenome Archive (EGA, https://ega-archive.org/, ID EGAC50000001278).

## Code Availability Statement

All code generated and used in this study is available upon request from the corresponding author.

## Authors’ contributions

Conceptualization: DOB and NH. Data curation: DH, JHS, JD, RA, AG, and NH. Formal analysis: DH, JHS, JD, RA, AG, CR, AQO, AB, SA, and NH. Funding acquisition: DH, NA, SW, MF, NM, IA, MTvM, DOB, and NH. Investigation: DH, JHS, JD, RA, AG, CR, AQO, AB, SA, and NH. Methodology: DH and NH. Project administration: DOB and NH. Resources: JPW, NA, SW, DR, LOF, MF, NM, IA, MTvM, DOB, and NH. Software: DH, MF, and AQO. Supervision: DOB and NH. Validation: DH, JHS, and JD. Visualization: DH, JHS, and JD. Writing – original draft: DH, JHS, JD, and NH. Writing – review & editing: All authors.

