## Supplementary_Material for "Inhibition of IGF1R by Linsitinib sensitizes cells to platinum-based chemotherapy in three-dimensional patient avatars of high-grade ovarian cancer"

**Running title**

IGF1R inhibition sensitizes ovarian cancer cells to cisplatin

**Corresponding author**

Dr. Nina Hedemann

[nina.hedemann@uksh.de](mailto:nina.hedemann@uksh.de)

**Supplementary Methods:**

**Analysis of whole-exome sequencing**

Whole-exome sequencing reads from tumour biopsies and matched patient-derived organoids were processed following the GATK4 best practices workflow for somatic short-variant discovery, implemented by the Nextflow-based nf-core/sarek pipeline (v3.4.0, <https://github.com/nf-core/sarek>) (1,2). The GATK resource bundle (3) for the GRCh38 human reference genome assembly (GenBank accession GCA_000001405.15) was used.

Variant detection was restricted to exome regions captured by the TWIST 2.0 WES kit. Somatic single nucleotide variants (SNVs) and small indels were called with *Mutect2* (GATK4 v4.4.0) in tumour-only mode with a panel of normals provided. Variant calls passing all *Mutect2* filters were selected and functionally annotated using Ensembl Variant Effect Predictor (VEP v110.0, cache version 101) (4), which added, among other annotations, SIFT and PolyPhen scores. For each variant, the most functionally severe VEP transcript consequence was retained. Finally, the somatic calls from the matched (i.e., per-patient) tumour biopsy and organoid samples were intersected using *bcftools* isec (v1.14) (5).

*Variant processing and comparative mutation analysis*

Whole-exome sequencing (WES) variants passing *Mutect2* filtering were imported into R (v4.5.2) (6). Mutation burden was calculated as the number of unique somatic variants per sample after removing duplicate entries based on chromosome, genomic position, reference allele, and alternate allele. For downstream analyses, variants were filtered to retain putative functional mutations. Synonymous variants, intronic, intergenic, upstream, downstream, untranslated region (3′UTR and 5′UTR), regulatory region, and non-coding transcript exon variants were excluded. Variants annotated with LOW or MODIFIER impact by the Ensembl Variant Effect Predictor (VEP) were removed. Missense variants predicted to be tolerated (or tolerated low confidence) by SIFT and benign by PolyPhen were excluded.

A dataset was generated by retaining (i) truncating variants (stop_gained, frameshift_variant, splice_acceptor_variant, splice_donor_variant, start_lost, and stop_lost) and (ii) high-confidence missense variants defined by either the presence of a COSMIC variant annotation (COSV) or concurrent prediction as deleterious by SIFT and probably damaging by PolyPhen. Variants lacking an annotated gene symbol were removed. A dataset was generated by retaining (i) truncating variants (stop_gained, frameshift_variant, splice_acceptor_variant, splice_donor_variant, start_lost, and stop_lost) and (ii) high-confidence missense variants defined by either the presence of a COSMIC variant annotation (COSV) or concurrent prediction as deleterious by SIFT and probably damaging by PolyPhen. Variants lacking an annotated gene symbol were removed. Frequently mutated passenger genes (OBSCN, AHNAK, AHNAK2, SYNE1, SYNE2, USH2A, FLG, PLEC, DST, NEB, HMCN1, MACF1, HSPG2, CENPB, CEP170, PHLDA1, APOB) and genes belonging to the MUC, DNAH, and SHANK families were excluded from downstream analyses. For oncoprint generation, mutation consequences affecting the same gene in the same sample were collapsed into a single representative event according to the following priority: stop_gained > frameshift_variant > splice variants > start_lost > stop_lost > inframe_deletion > inframe_insertion > missense_variant. A gene-by-sample mutation matrix was generated, samples were ordered by patient with tissue preceding organoid samples, and patients were displayed as column groups. Mutation consequence classes were color-coded, and sample mutation burden and gene mutation frequency were displayed as barplot annotations using *ComplexHeatmap* (7). Mutation retention between matched tissue and organoid samples was assessed using exact genomic variants. Within each patient, unique mutations were defined by chromosome, genomic position, reference allele, and alternate allele. Each mutation was classified as Shared (present in both tissue and organoid), Tissue-only, or Organoid-only. Per-patient mutation retention fractions were calculated and visualized as stacked bar plots and boxplots using *ggplot2* (8).

All analyses and visualizations were performed in R (v4.5.2) (6) using the packages *dplyr* (v1.1.4) (9), *tidyr* (v1.3.2) (10), *ggplot2* (v4.0.1) (8), *ComplexHeatmap* (v2.26.1) (7), *circlize* (v0.4.17) (11), *grid* (base R v4.5.2) (6), and *readxl* (v1.4.5) (12).

**Analysis of bulk RNA sequencing**

Quality of raw reads was analyzed by *fastqc*. In order to obtain the matrix of gene counts, a custom pipeline written using the python workflow manager *Snakemake* available on <https://github.com/aqvd/snakemake_workflows/blob/main/Chip-Seq/Snakefile_RNAseq.py> was used. Briefly, raw reads are mapped to the Human reference genome (GRCh38) using *hisat2*. Alignments with both pairs aligned in the proper orientation are used to quantify gene expression using *htseq-count*. Gene annotation from Ensembl (release 97) was used. The matrix with gene expression counts created from *htseq-count* was used as starting point for Differential Expression Analysis. Raw gene-level count matrices were imported into R using *dplyr* and *readxl*. Genes with low expression (<10 across all samples) were excluded from further analysis. Sample metadata were integrated and samples were classified into biological groups (Tissue, Organoid).

Differential gene expression for pairwise group comparisons was performed using the linear modelling framework implemented in *limma* (v3.66.0) (13,14). Raw count data were normalized using the trimmed mean of M-values (TMM) method implemented in *edgeR* (v4.8.2) (15), followed by *voom* (13) transformation to model the mean–variance relationship of the normalized expression data. Group-specific design matrices were constructed without an intercept, and contrasts were defined for each pairwise comparison. For the comparison of Tissue versus Organoid samples, the patient was included as a blocking factor to account for the paired sample structure. Inter-sample correlation was estimated using *duplicateCorrelation*, followed by linear model fitting with the estimated consensus correlation. Empirical Bayes moderation was subsequently applied to obtain moderated t-statistics. Genes with adjusted p < 0.05 and |log2 fold change| > 1 were considered differentially expressed for visualization purposes. Volcano plots were generated using *ggplot2*.

To visualize global transcriptional patterns, gene-wise variance across samples was calculated and the 1000 most variable genes were selected. Expression values were z-score scaled per gene and heatmaps were generated using *pheatmap* (v1.0.13) (16), with hierarchical clustering applied to both rows and columns. Pairwise sample–sample correlations were computed using Pearson correlation on the filtered log2-transformed expression matrix and then visualized as clustered heatmaps using *pheatmap*, applying correlation-based hierarchical clustering. Principal Component Analysis (PCA) was performed using the *prcomp* function in base R on centered expression values. PCA plots were generated using *ggplot2* (v4.0.1) and *ggrepel* (v0.9.6) (17). Differential gene expression analysis was performed using *limma*. Log2-transformed counts were modelled using linear models with empirical Bayes moderation. Genes with p < 0.05 and |log2 fold change| > 1 were considered differentially expressed for visualization purposes. Volcano plots were generated using *ggplot2*.

Gene set enrichment analysis (GSEA) was performed using *fgsea* (v1.36.2) (18) with the multilevel implementation. Gene sets were retrieved from MSigDB (19) via *msigdbr* (v25.1.1), including Hallmark (H), Reactome (C2:REACTOME), and Gene Ontology Biological Process (C5:GO:BP) collections. Pathways with gene set sizes between 15 and 1000 were analyzed. Normalized enrichment scores (NES) and adjusted p-values were calculated for each pathway. For each comparison, enrichment results were exported as Excel files. The top 15 positively and negatively enriched pathways (ranked by adjusted p-value) were visualized as dot plots using *ggplot2*. Pathway enrichment networks were generated using *igraph* (v2.2.2) (20), *ggraph* (v2.2.2) (21), and *tidygraph* (v1.3.1) (22). Pathways were connected based on pairwise Jaccard similarity of their constituent genes, with edges retained at a Jaccard overlap ≥ 0.15. Enriched pathways (adjusted p < 0.10) were grouped into modules using Louvain community detection. To improve readability, pathway names were simplified by removing database-specific prefixes and generic terms, and module labels were generated from the most frequent informative terms within each module.

To estimate the relative representation of major cellular compartments in tissue and organoid samples, a marker-based expression analysis was performed on the subset comprising all Tissue samples and organoid samples. Count data were normalized using the trimmed mean of M-values (TMM) method implemented in *edgeR*. Cell-compartment scores were estimated using single-sample gene set enrichment analysis (ssGSEA) implemented in *GSVA* (v2.4.8) (23). Marker gene sets were defined for epithelial, proliferative, cancer-associated fibroblast (CAF), endothelial, and immune compartments. Normalized marker-gene expression was visualized using *pheatmap* with genes grouped according to their respective cellular compartment and samples annotated by sample type. ssGSEA scores were compared between Tissue and Organoid samples and visualized using boxplots, with individual samples shown and patient-matched samples.

**Supplementary figures and tables:**

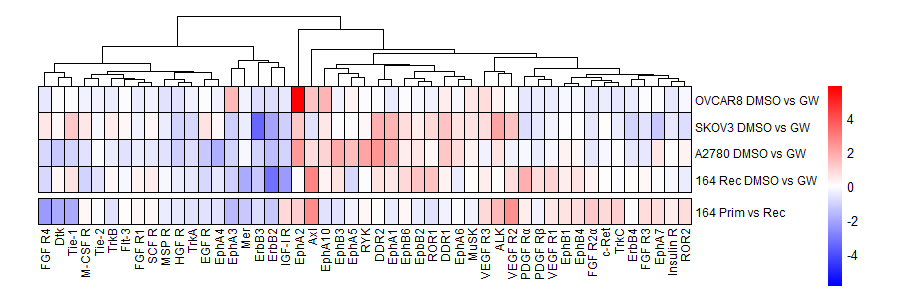

**Supplementary Figure 1: Heatmap of all comparisons using the Proteome Profiler Human Phospho-RTK Array Kit.** Z-normalized rows are shown.

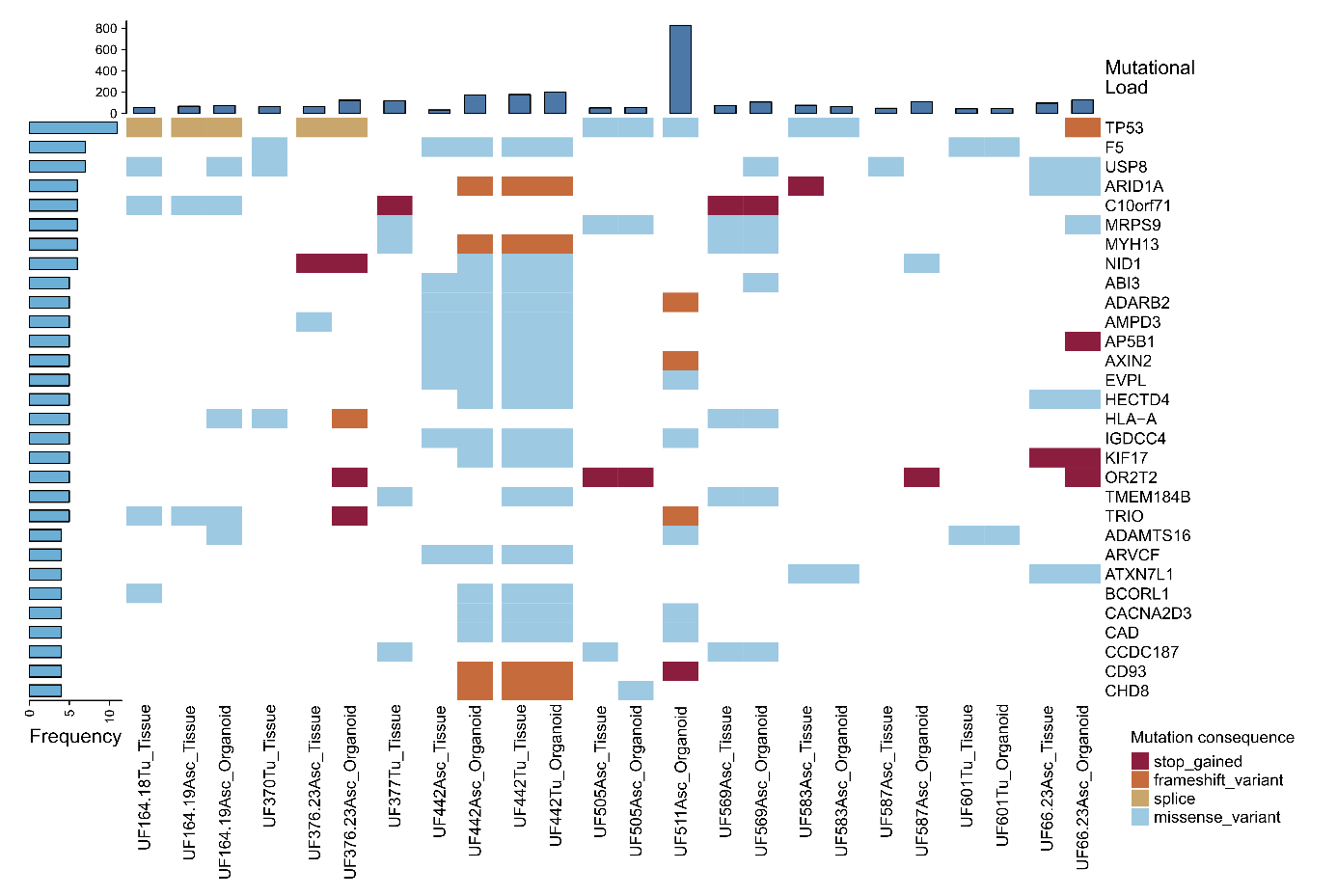

**Supplementary Figure 2: Oncoprint plot of all included patients.**

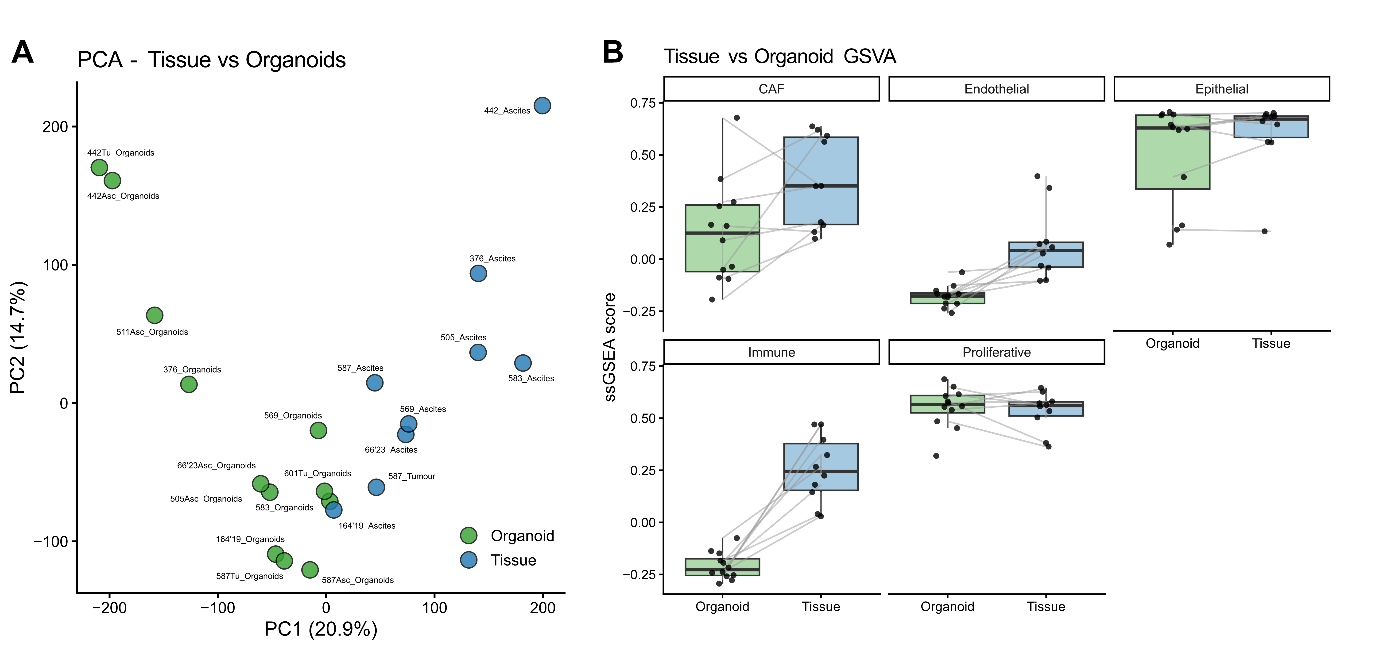

**Supplementary Figure 3: Supplementary analyses of bulk mRNA sequencing data. A** Principal component analysis of tissue and organoid samples. **B** Deconvolution-like analysis of present compartments in all samples by marker transcript expression for cancer-associated fibroblasts (CAF), endothelial, epithelial, immune, and proliferative cells.

**Supplementary table 1: Patient characteristics**

| **Patient ID** | **Tissue type** | **Type of model used** | **Stage** | **Age at surgery** |
| --- | --- | --- | --- | --- |
| **UF164** | HGSOC | Spheroids & Organoids | IIIc | 70 |
| **UF370** | LGSOC | Spheroids | IIIc | 37 |
| **UF377** | HGSOC | Spheroids | IIIc | 68 |
| **UF442** | HGSOC | Organoids | IIIa | 42 |
| **UF511** | HGSOC | Organoids | IIIb | 52 |
| **UF505** | HGSOC | Organoids | IIIa | 60 |
| **UF66** | HGSOC | Organoids | IIIc | 52 |
| **UF376** | HGSOC | Organoids | IIIc | 74 |
| **UF583** | CUP | Organoids | III | 65 |
| **UF587** | HGSOC | Organoids | IIIa | 55 |
| **UF601** | MLA | Organoids | IVb | 61 |
| **UF569** | HGSOC | Organoids | III | 83 |

Abbreviations: HGSOC: High-Grade Serous Carcinoma; LGSOC: Low-Grade Serous Carcinoma; CUP: Carcinoma of Unknown Primary; MLA: Mesonephric-like adenocarcinoma

**Supplementary table 2: Raw values of the comparisons using the Proteome Profiler Human Phospho-RTK Array Kit.**

|  | **OVCAR8**  **DMSO vs GW** | **SKOV3**  **DMSO vs GW** | **A2780**  **DMSO vs GW** | **164 Rec**  **DMSO vs GW** | **164**  **Prim vs Rec** |
| --- | --- | --- | --- | --- | --- |
| **ALK** | 0.36 | 0.19 | 0.161 | -0.03 | 0.53 |
| **Axl** | 1.37 | -0.31 | 0.214 | 0.48 | 0.75 |
| **c-Ret** | -0.31 | -0.19 | -0.181 | -0.04 | 0.36 |
| **DDR1** | 0.52 | 0.06 | 0.375 | 0.01 | 0.1 |
| **DDR2** | 0.03 | 0.16 | 0.87 | 0.08 | 0.19 |
| **Dtk** | 0.02 | -0.15 | -0.605 | -0.02 | -0.25 |
| **EGF R** | 0.03 | -0.07 | -0.589 | -0.23 | 0.02 |
| **EpbB2** | -0.1 | -0.11 | 0.092 | 0.2 | 0.08 |
| **EphA1** | -0.24 | 0.14 | 0.631 | 0.05 | 0.07 |
| **EphA10** | 1.71 | -0.1 | 0.279 | 0 | 0.03 |
| **EphA2** | 5.79 | 0.04 | 0.819 | -0.07 | 0.43 |
| **EphA3** | 1.61 | -0.4 | -0.505 | -0.27 | -0.17 |
| **EphA4** | -0.18 | -0.15 | -0.831 | -0.16 | 0.03 |
| **EphA5** | 0.45 | -0.21 | 0.497 | -0.21 | 0.1 |
| **EphA6** | -0.02 | -0.06 | 0.187 | -0.12 | 0.17 |
| **EphA7** | 0.07 | -0.43 | 0.075 | -0.06 | 0.33 |
| **EphB1** | -0.04 | -0.21 | -0.019 | 0.03 | 0.32 |
| **EphB3** | -0.16 | -0.21 | 0.658 | 0.07 | 0.02 |
| **EphB4** | -0.05 | -0.21 | -0.056 | 0.08 | 0.34 |
| **EphB6** | 0.07 | -0.05 | 0.059 | 0.12 | 0.2 |
| **ErbB2** | -0.62 | -0.57 | -0.714 | -0.67 | -0.1 |
| **ErbB3** | -0.61 | -0.84 | -0.516 | -0.28 | 0 |
| **ErbB4** | -0.31 | -0.39 | -0.339 | -0.04 | 0.17 |
| **FGF R1** | -0.33 | -0.24 | -0.295 | 0.01 | 0.21 |
| **FGF R2α** | -0.44 | -0.29 | -0.313 | 0 | 0.45 |
| **FGF R3** | 0.08 | -0.32 | -0.346 | -0.02 | 0.33 |
| **FGF R4** | -0.36 | -0.1 | -0.454 | -0.21 | -0.35 |
| **Flt-3** | 0.11 | -0.16 | -0.377 | -0.09 | 0.18 |
| **HGF R** | -0.47 | -0.38 | -0.557 | -0.14 | 0.05 |
| **IGF-I R** | -0.34 | -0.41 | -0.516 | -0.5 | 0.37 |
| **Insulin R** | -0.35 | -0.29 | -0.105 | -0.09 | 0.27 |
| **M-CSF R** | -0.13 | -0.09 | -0.367 | -0.24 | 0.22 |
| **Mer** | -0.19 | -0.26 | -0.177 | -0.43 | -0.09 |
| **MSP R** | -0.46 | -0.26 | -0.377 | -0.08 | 0.07 |
| **MuSK** | 0.58 | -0.08 | -0.011 | -0.04 | 0.11 |
| **PDGF Rα** | -0.38 | -0.34 | -0.202 | 0.3 | 0.26 |
| **PDGF Rβ** | -0.31 | -0.29 | -0.265 | 0.1 | 0.11 |
| **ROR1** | -0.2 | -0.03 | -0.03 | 0.2 | 0.03 |
| **ROR2** | -0.05 | -0.33 | -0.012 | -0.13 | 0.33 |
| **RYK** | 0.05 | -0.15 | 0.689 | -0.07 | 0.2 |
| **SCF R** | -0.13 | -0.16 | -0.322 | 0.03 | 0.2 |
| **Tie-1** | 0.04 | 0.05 | -0.491 | 0.07 | -0.26 |
| **Tie-2** | -0.16 | -0.23 | -0.144 | -0.18 | 0.15 |
| **TrkA** | -0.11 | -0.35 | -0.427 | -0.16 | 0.03 |
| **TrkB** | -0.28 | -0.12 | -0.262 | -0.01 | 0.02 |
| **TrkC** | -0.35 | -0.26 | -0.13 | -0.06 | 0.41 |
| **VEGF R1** | -0.25 | -0.25 | -0.204 | 0.15 | 0.28 |
| **VEGF R2** | 0.1 | 0.07 | -0.238 | 0.1 | 0.72 |
| **VEGF R3** | 0.9 | -0.04 | -0.209 | 0.02 | 0.36 |

**Supplementary table 3: Antibody information**

| **Target** | **Host** | **Vendor** | **Application** | **Dilution** |
| --- | --- | --- | --- | --- |
| **Primary antibodies** | | | | |
| α-pIGF-R1 | Rabbit | Cell Signaling, #3918, RRID:AB_10548764 | WB | 1:1000 |
| α-IGF-R1 | Mouse | ProteinTech, 66283-1-Ig, RRID:AB_2881666 | WB | 1:1000 |
| α-c/PARP1 | Rabbit | Cell Signaling, #9542, RRID:AB_2160739 | WB | 1:1000 |
| α-pAKT1 | Rabbit | Cell Signaling, #4058, RRID:AB_331168 | WB | 1:1000 |
| α-AKT | Mouse | Cell Signaling, #2920, RRID:AB_1147620 | WB | 1:1000 |
| α-pERK1/2 | Mouse | Cell Signaling, #9106, RRID:AB_331768 | WB | 1:1000 |
| α-ERK1/2 | Rabbit | Cell Signaling, #9102, RRID:AB_330744 | WB | 1:1000 |
| α-GAPDH | Mouse | Santa Cruz, sc-365062, RRID:AB_10847862 | WB | 1:1000 |
| α-KI67 | Rabbit | Abcam, ab16667; RRID:AB_302459 | IF | 1:1000 |
| **Secondary antibodies** | | | | |
| α-Rabbit HRP | Goat | Cell Signaling, #7074, RRID:AB_2099233 | WB | 1:3000 |
| α-Mouse HRP | Horse | Cell Signaling, #7076, RRID:AB_330924 | WB | 1:3000 |
| α-Rabbit A647 | Donkey | Jackson ImmunoResearch, 711-605-152, RRID:AB_2492288 | IF | 1:100 |
| **Dyes** | | | | |
| Hoechst33342 | - | Thermo Fisher, H1399 | IF | 10 µg/ml |
